# Male-killing *Wolbachia* drive evolution of the core sex determination gene *doublesex*

**DOI:** 10.64898/2026.12.04.771341

**Authors:** Emily A Hornett, Hiroshi Arai, Louise A Reynolds, Matthew Gemmell, Chris D Jiggins, Ilik J Saccheri, Nina Wedell, Gregory D D Hurst

## Abstract

Sex determination systems in arthropods present a contrast to other developmental pathways in that a common problem – differentiation into male and female forms – is underpinned by diverse genetic architecture. Within this system, the core organiser of sexual differentiation – the gene *doublesex* – is known to evolve in response to the requirements of sexual dimorphism. In this study, we present a second driver of the evolution of *doublesex*, in the form of selection to avoid the action of male-killing bacteria. We show that selection to suppress male-killing in the butterfly *Hypolimnas bolina* is tightly associated with the spread of a novel additional rearranged copy of *doublesex, Hbdsx2*. Population genomic analysis comparing variation in sympatric samples taken in 2001 (before suppressor spread) and 2010 (5-8 years after spread) revealed genetic differentiation to be highest at the *dsx*-*Hbdsx2* locus and that the novel *Hbdsx2* copy had attained 98% frequency in the post-invasion sample. *Hbdsx2* is expressed in males, producing a unique male-specific isoform alongside multiple additional isoforms predicted to encode proteins with intact female-like dimerization domains. We conclude that the evolution of this core organiser of male and female differentiation has been driven by the need to avoid sex specific killing. The widespread nature of male-killers, the diverse ways in which they interact with host sex determination systems, and the frequency with which suppression of male-killing has evolved, argues for a broad role of these microbes in driving the evolution of sex determining systems.

## Introduction

Development into male and female forms occurs across the tree of animal life. However, the genetic basis through which sex determination and differentiation is achieved is highly variable (1). Sex determination can be separated into upstream factors, the initial ‘master’ signals that define male and female early in development, and downstream factors that then stably control the onward process of sexual differentiation. Variation exists in both elements. Upstream variation exists in terms of the presence of heteromorphic sex chromosomes, how these align with sex, and how they initiate male and female identity (1). In arthropods, these upstream elements entrain a common central organiser gene *doublesex* that is differentially spliced, with the resulting proteins DSXM and DSXF establishing male and female differentiation, respectively. Whilst the organizer role of *doublesex* itself is conserved, its copy number, exon structure, and splicing are evolutionarily labile (2, 3).

The evolutionary forces driving the diversity of sex determining mechanisms have long been a topic of debate (4). Traditional drivers of sex determination evolution include selection to adjust sex ratios (5), intra-locus sexual conflict (6), the degeneration of sex determiners through Muller’s ratchet (7), sex ratio drive (8), and selection to establish sexual dimorphism (9). For instance, *doublesex*, the core organiser of male/female differentiation, has commonly evolved in response to the requirements for novel male or female-specific phenotypes (3, 10-13).

More recently, heritable microbial symbionts have been established as an alternate driver of sex determination system evolution (14). This process has been demonstrated for feminizing *Wolbachia* symbionts in isopods and butterflies, where species that were ancestrally female heterogametic evolved to lose sex chromosomes, with symbiont presence and action becoming the new sex determining mechanism (15-17). In the pill woodlouse, a nuclear insert of the feminizer later reestablished a new sex determining factor in the nuclear genome, a ‘neo-W’ (18).

It has been hypothesized that evolution of sex determination systems may be driven more widely by a second class of heritable symbionts: those that kill male hosts during embryonic development (14). Male-killing microbes are diverse and also infect diverse arthropod species (19). Inherent in the male-killing process is the interface with the sex determination system of the host. It is known that male-killing microbes interact with sex determination genes (e.g. *Masculinizer*, an upstream component in Lepidoptera) (20, 21), and through this activity affect splicing of *doublesex*. Other male-killers interface with allied sexually dimorphic elements such as the dosage compensation system, through targeting the dosage-compensated male X chromosome (22, 23). It has been hypothesized that the host response to rescue males will therefore involve changes in the part of the sex determination system with which male-killers interact (14). However, whilst the evolution of suppression of male-killing has been broadly evidenced (24-26), its genetic basis, and the involvement of sex determining genes, has yet to be elucidated.

The butterfly *Hypolimnas bolina* is a model system for the spread of male-killing suppression in nature. Across its range, *H*.*bolina* harbours two closely related strains of male-killing *Wolbachia* bacteria, and it has evolved to suppress male-killing by one of them (27). Invasion and fixation of suppression of this strain occurred in Southeast Asian populations of the butterfly in the last 100 years (28), with a real time observation of suppressor spread in Samoan populations between 2001 and 2005 (29). A combination of recombinational mapping and analysis of population genetic changes associated with the spread of suppression in Samoa led to the conclusion that suppression was controlled by a single locus on one chromosome (30, 31). It was noted that *doublesex* is known to be present in the corresponding locality of the genome in the silkworm, *Bombyx mori* (chromosome 25). Given that synteny in Lepidoptera is commonly conserved, this observation made *doublesex* the prime candidate for the target of selection (30). Consistent with this thesis, male-killing *Wolbachia* have been demonstrated to interfere with *doublesex* expression in Lepidoptera (for e.g. (21)),

In this study, we examined the genetic basis of male-killer suppression in *H. bolina*. First, we assembled the genome of *H. bolina* from a population without the suppressor and established with precision the genomic region under selection by comparing genomic variation in populations pre- and post-suppressor spread. We then compared the structure and coding content of the region identified as the target of selection, demonstrating that individuals with the suppressor carried an additional copy of *doublesex*, absent in individuals without the suppressor. Finally, we confirmed that the additional copy is expressed, and that both male and female individuals with the suppressor express multiple novel isoforms of *doublesex*. We conclude that the evolution of male-killer suppression in *H. bolina* is associated with a second copy of the *doublesex* gene that is colinear with the ancestral copy but rearranged in terms of exon order and content. These data collectively indicate that the spread of suppression of male-killing involves duplication of *doublesex* and provides strong support that changes in sex determining loci underpin the evolution of suppression.

## Results

### 1. The selective sweep of the suppressor in Samoa centres on *doublesex*

Whole genome analysis of genetic differentiation between Samoan *H. bolina* females collected in 2001, when male-killing was evident, and females collected in 2010 following spread of male-killing suppression, was conducted by mapping reads from these individuals to the genome of a suppressor-free individual. This analysis revealed that on one contig only, a single region was highly differentiated between the two time points, with an imprint of selection over a 6Mb region (Figure 1A, Figure S1). The region is congruent with that previously identified as containing the host suppressor of male-killing via physical linkage mapping (30). The finer scale resolution afforded by the population genomic comparison conducted here, narrowed the region of highest differentiation between the 2001 and 2010 populations to one containing the sex-determining gene *doublesex* (Figure 1B). In this region, peak *F*_ST_ was 0.96, reflecting almost fixed differentiation at this genomic location between populations before and after suppressor spread in Samoa.

**Figure 1.**
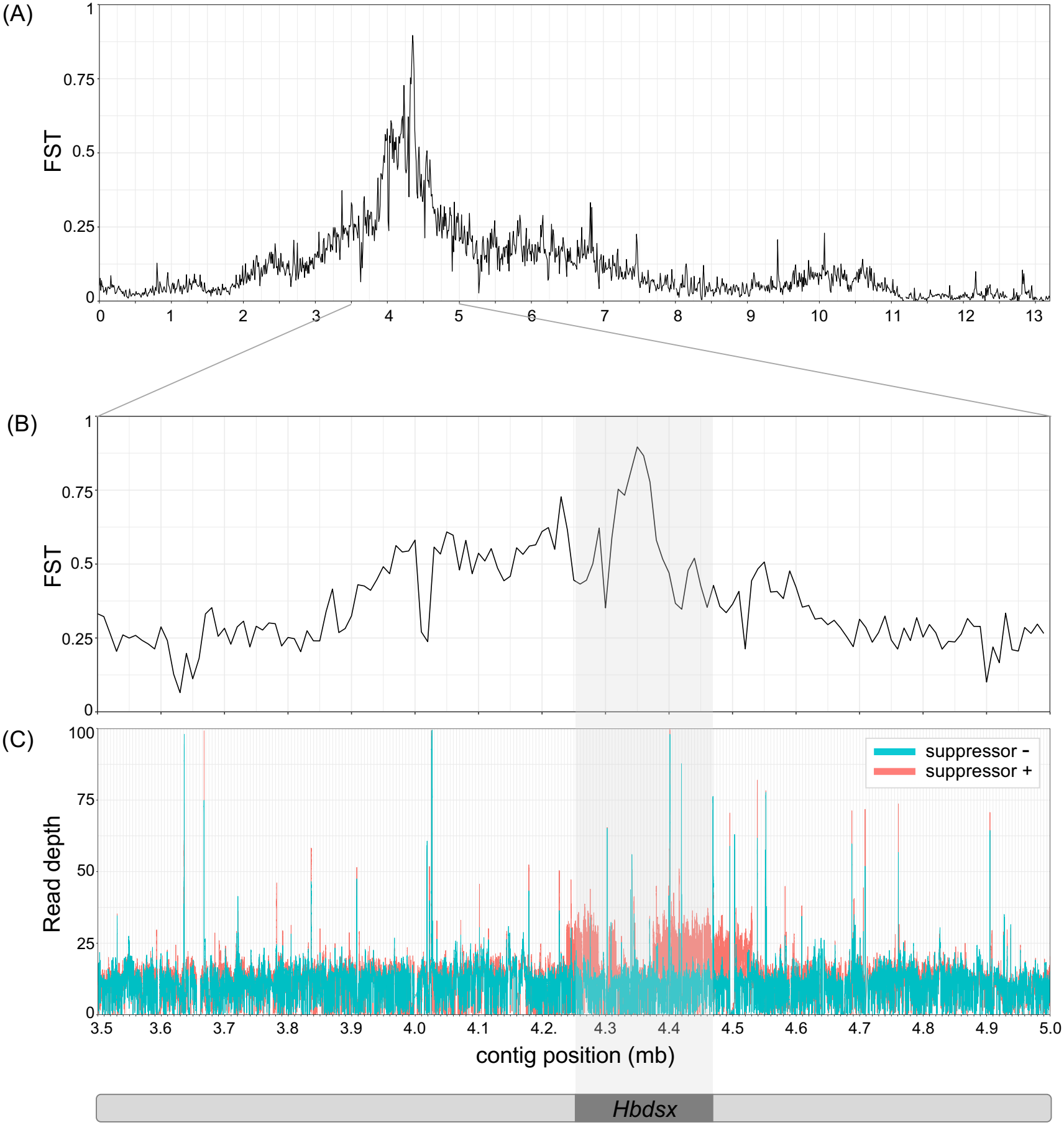
Genetic differentiation and read depth for Samoa populations pre- and post-suppressor spread across the genomic contig containing *doublesex*. *F*_ST_ between *H. bolina* Samoa populations lacking (2001) and carrying (2010) the suppressor of male-killing: **(A)** across the 13Mb contig containing *Hbdsx*, and **(B)** across a zoomed in 1.5 mb region. In **(C)** read depth at each position is depicted for samples lacking (2001 - blue) and carrying (2010 - red) the suppressor. In all cases sample reads were mapped to the Moorea genome lacking the suppressor.

The peak of *F*_ST_ observed did not present a classic ‘bell curve’ pattern, with the highest *F*_ST_ peak adjacent to areas of lower *F*_ST_. While mapping of reads from the 2001 population (pre-suppressor spread) to the reference genome (a suppressor-deficient individual) showed even read depth along the region, mapping of reads from 2010 suppressor-carrying individuals (post-suppressor spread) indicated localised regions of double read depth within the highly differentiated region. These data imply duplication at these 2X sequence coverage regions within the genome and are coincident with *F*_ST_ dips around the peak (a non-duplicated region) (Figure 1C).

### 2. Comparative genomics reveals a novel second copy of *doublesex* exclusive to individuals harbouring suppressor

We next investigated the genomic architecture of suppressor-deficient and suppressor-bearing individuals. As the regions directly flanking peak differentiation indicated presence of a duplication, with approximately two-fold higher sequence coverage (Figure 1C), we compared the structure of this region in the genome lacking a suppressor to that in a genome containing the suppressor. Whereas the suppressor-deficient butterfly (from Moorea, French Polynesia) carried a single *doublesex* copy, the suppressor-bearing Southeast Asian butterfly carried an additional *doublesex* copy, which we term *Hbdsx2*, together with several duplicated protein-coding genes (Figure 2A). *Hbdsx2* was located adjacent to the original *doublesex* copy (*Hbdsx1*) and exhibited extensive genomic rearrangements compared to *Hbdsx1* and its surrounding region (Figure 2B). The rearrangements accord with analysis of read depth in the Samoan individuals, with double read depth for regions that are present in both *Hbdsx1* and *Hbdsx2*, and standard read depth for regions that are present in *Hbdsx1* but absent in *Hbdsx2*. Apart from the unc-112-related protein, the protein-coding genes within the duplicated region (copy 2) encoded amino acid sequences identical to those of their corresponding copies in the original region (copy 1).

**Figure 2.**
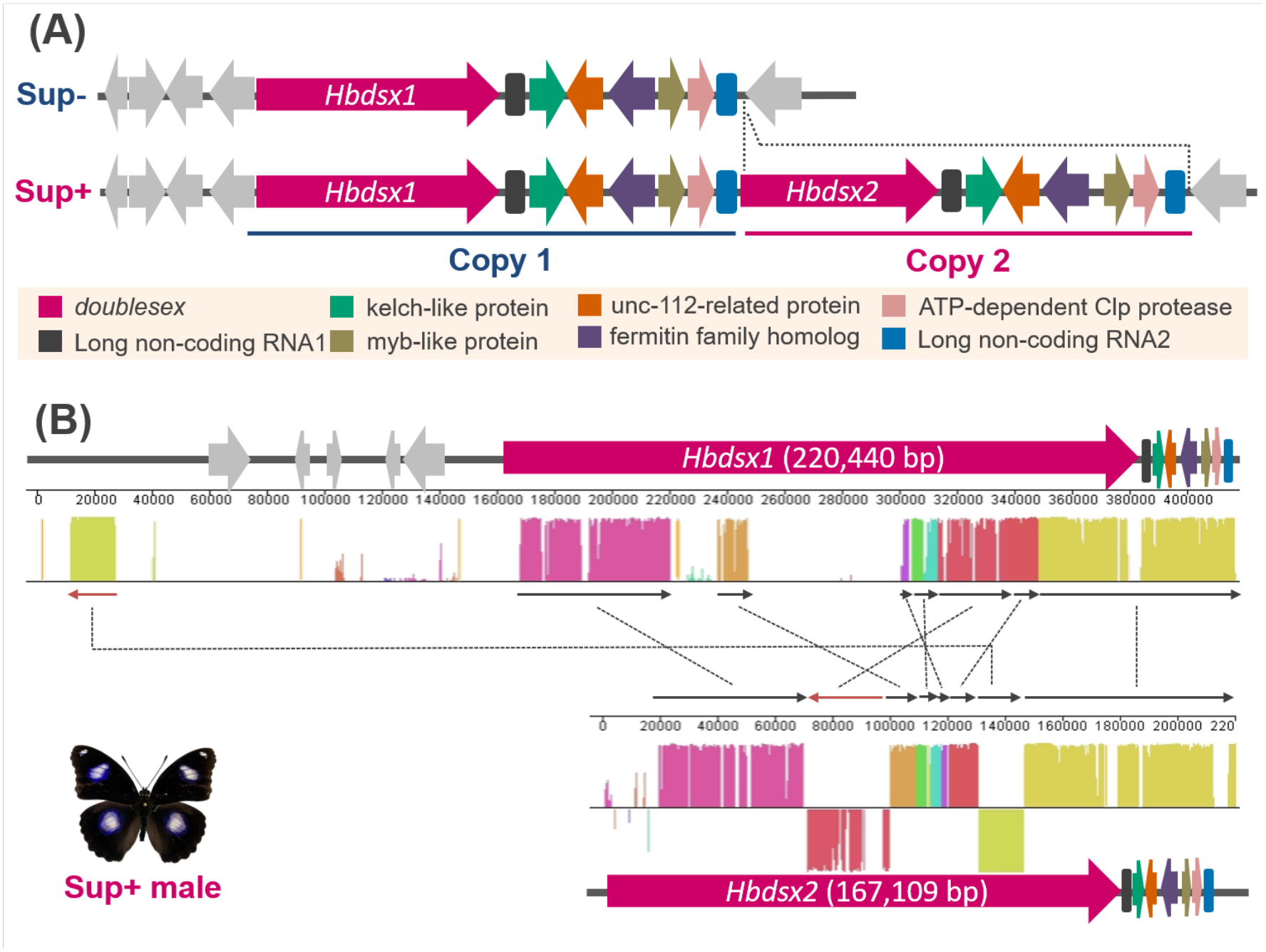
Genomic architecture of the suppressor-associated region in *H. bolina*. (**A**) Schematic representation of the region of high genetic differentiation (*F*_ST_) surrounding *doublesex* in suppressor-deficient (Sup−, Moorea) and suppressor-bearing (Sup+, Southeast Asia) *H. bolina*. The suppressor-bearing genome contains a duplicated region (copy 2) comprising an additional *doublesex* gene together with five other protein-coding genes and two predicted long non-coding RNAs (lncRNAs). Arrows indicate the orientation and identity of annotated genes and lncRNAs; arrow lengths and intergenic distances are not drawn to scale. (**B**) Sequence homology between the original region (copy 1) and the duplicated region (copy 2) in the suppressor-bearing *H. bolina* genome. Homologous regions are highlighted by matching colours and connected by dashed lines. Black arrows indicate homologous regions in the same orientation, whereas red arrows indicate regions that are inverted between the two copies. Gene colours correspond to those shown in panel (A).

We re-examined population differentiation in the light of the paralogous copy of *doublesex* and typed individuals from Samoa for copy number of *Hbdsx2* on the basis of read depth profiles (shared regions expected to have 2X coverage for a *Hbdsx2/ Hbdsx2* homozygote, 1.5X coverage for a *Hbdsx2/-* heterozygote, and 1X coverage where it is absent). As expected, no individual from the 2001 population carried *Hbdsx2*, whereas it was present in all individuals of the 2010 sample (41 *Hbdsx2/ Hbdsx2* homozygote individuals, 1 *Hbdsx2/ -* heterozygote). The frequency of *Hbdsx2* in the 2010 sample was 0.988 (95% CI on frequency of *Hbdsx2*: 0.935 ≤ p ≤ 0.999). For the *Hbdsx2* locus itself, *F*_ST_ was estimated at 0.988 (32).

### 3. *Hbdsx2* is only present where suppression is observed

We then tested whether the *Hbdsx2* duplication found in the Southeast Asian genome and in Samoan 2010 individuals was associated with the suppression phenotype across *H. bolina* populations. Genome assembly and mapping of Nanopore reads confirmed the presence of two tandem *doublesex* copies in *H. bolina* from Ishigaki (Japan; *H. bolina kezia*, form *kezia*) and Yogyakarta (Indonesia; *H. bolina bolina*, form *nerina*), both populations in which suppression occurs (27) (Figure S2).

PCR assays confirmed the presence of *Hbdsx2* in a further four locations across the range of the butterfly where the suppression phenotype (*Wolbachia*-infected males) has been observed (33). In contrast, *Hbdsx2* was absent in samples from five populations where the suppressor has not been observed (33). As noted previously, it was also absent in samples from Samoa (2001), prior to the spread of the suppressor mutation (Figure 3; Figure S3). Notably, the PCR assay targeted a structural variant specific to *Hbdsx2* that is absent from the ancestral *Hbdsx1* copy in the Southeast Asian butterfly. The presence of this shared structural variant in both Asian populations and Samoa in 2010 is consistent with the previous inference (30) that the spread of suppression in Samoa involved migration from western (Asian) populations where the suppressor was already established.

**Figure 3.**
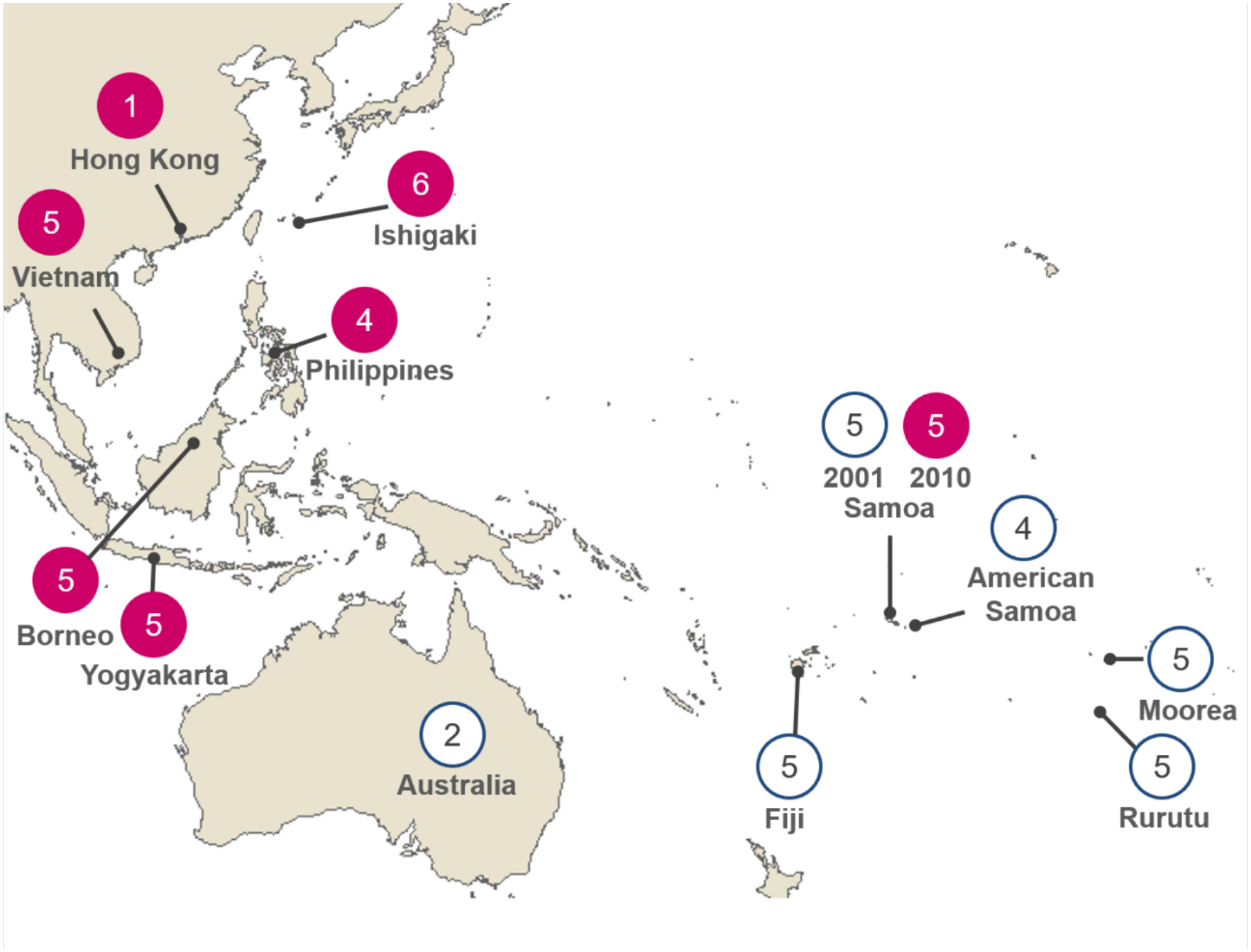
Geographic distribution of the *doublesex* duplication-associated marker across *H. bolina* populations. Magenta and white circles indicate samples in which the duplicated *doublesex, Hbdsx2*, was present or absent, respectively. Numbers within circles indicate the number of individuals tested with the corresponding marker status. Samples were collected in Hong Kong (1999), Vietnam (2004), the Philippines (2004), Borneo (2001), Yogyakarta (2024), Australia (2004), Fiji (1999), American Samoa (2001), Moorea (2004), Rurutu (2004), and Samoa (2001 and 2010).

### 4. *Hbdsx2* is expressed and creates novel isoforms in *H. bolina* embryos

The gene *doublesex* achieves sexual differentiation through sex-specific alternate splicing during embryonic development. Female-specific isoforms are longer than male-specific isoforms and encode a complete dimerization domain. We investigated *doublesex* isoforms expressed during late embryogenesis for male and female embryos with and without *Hbdsx2*. As previously shown (27), males and females that lack male-killing suppression expressed distinct isoforms consistent with their genetic sex. In contrast, individuals carrying the suppressor expressed additional isoforms that were not detected in the suppressor-deficient background (Figure 4A).

**Figure 4.**
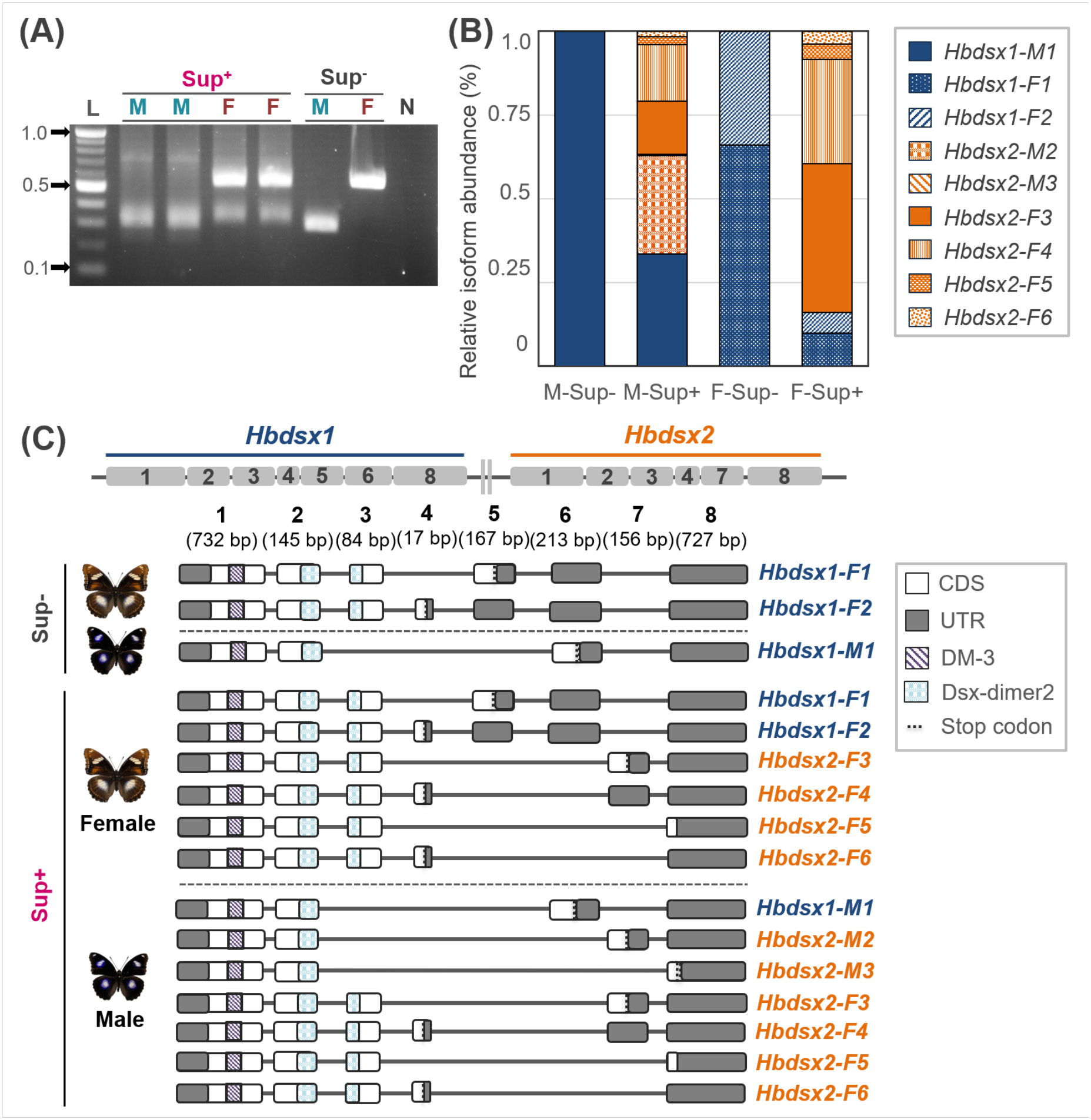
Duplication of *doublesex* generates novel isoforms in suppressor-bearing individuals. (**A**) *Hbdsx* expression patterns in embryos with (Sup+) or without (Sup−) the suppressor. M and F indicate male and female embryos, respectively. (**B**) Relative abundance of *Hbdsx* isoforms in late-stage embryos determined by amplicon sequencing, calculated as the number of reads assigned to each isoform divided by the total number of reads assigned to *Hbdsx* isoforms. Sup− and Sup+ indicate suppressor-deficient and suppressor-bearing individuals, respectively. The total number of reads and the number of reads assigned to each *Hbdsx* isoform are provided in Table S1. **(C)** Exon structures of *Hbdsx* isoforms identified by molecular cloning and sequencing. *Hbdsx1* comprises seven exons, whereas the suppressor-specific duplicated copy, *Hbdsx2*, comprises six exons. F- and M-type isoforms are defined by their exon structure rather than by sex-specific expression; F-type isoforms retain the long *doublesex* dimerization domain containing exon 3, whereas exon 3 is spliced out in M-type isoforms. Isoforms are labelled in dark blue or orange according to their origin from *Hbdsx1* or *Hbdsx2*, respectively.

Using our knowledge of the architecture of suppression we investigated transcript diversity at the sequence level and assigned individual isoforms to either *Hbdsx1* or *Hbdsx2*. In Lepidoptera, female-type *doublesex* splicing is considered the default, whereas male-specific isoforms are generated through sex-specific alternative splicing (34). Canonically, female-specific isoforms carry a long *dsx*-2 dimer domain encoded across exons 2 and 3, whereas exon 3 is spliced out in males, producing a shortened domain (2). Consistent with this pattern, suppressor-free females expressed two female-specific isoforms (*Hbdsx1-F1* and *Hbdsx1-F2*), while suppressor-free males expressed a male-specific isoform (*Hbdsx1-M1*). These isoforms contain exons 5 or 6, both of which are absent from *Hbdsx2*.

Individuals carrying the suppressor retained these ancestral *Hbdsx1*-derived isoforms but additionally expressed a diverse set of novel isoforms derived from *Hbdsx2*. Two of these novel isoforms (*Hbdsx2-M2* and *Hbdsx2-M3*) were male-specific, whereas the remaining isoforms were detected in both sexes. Notably, four *Hbdsx2*-derived isoforms (*Hbdsx2-F3, Hbdsx2-F4, Hbdsx2-F5*, and *Hbdsx2-F6*) retained the canonically ‘female-specific’ exon 3 and were predicted to encode female-type DSX proteins yet were expressed in both male and female late-stage embryos (Figure 4B), indicating a departure from the typical sex-specific splicing pattern. Many *Hbdsx2*-derived transcripts also contained a new exon (exon 7), homologous to a region approximately 140 kb upstream of *Hbdsx1* (Figure S4). Overall, *Hbdsx2*-derived transcripts accounted for 66% of transcripts in suppressor-bearing males and 84% in suppressor-bearing females (Figure 4C). Among male-specific transcripts, *Hbdsx2-M2* was particularly abundant, representing 28% of all identified transcripts and 47% of male-form transcripts, whereas *Hbdsx2-M3* was rare.

Together, these findings demonstrate that the second *doublesex* copy, *Hbdsx2*, is transcriptionally active, produces female-type isoforms in both sexes alongside novel male-specific isoforms. All *Hbdsx2* transcripts we detected encoded intact DM-3 DNA binding domains required for any resultant protein to act as a transcription factor. Thus, we conclude *Hbdsx2* is expected to make functional DSX proteins, with four of the predicted proteins being non-canonical in terms of female *dsx-2* dimer domains being present in both sexes of butterfly.

## Discussion

The evolutionary forces shaping the diversity of sex determination systems have long been debated. Unlike other core developmental pathways, sex determination mechanisms vary widely across taxa (1). The only conserved component across insects is *doublesex* (*dsx*), a downstream transcription factor whose differential sex-specific splicing determines dimorphic male and female morphology. However, *doublesex* itself is evolutionarily dynamic despite its conserved organisational role (35). Its sequence and genomic structure vary substantially among insects and, in some cases, even within species, as exemplified by its diversification underlying wing pattern variation in *Papilio* butterflies (36).

In this study, we report that the spread of suppression of the action of male-killing bacteria in Samoan *H. bolina* butterflies is associated with intense selection at the genomic region containing *doublesex*. This conclusion is evidenced by profound genetic differentiation between pre- and post-suppressor populations at this single genomic locus. Genome sequence comparisons revealed the presence of *Hbdsx2*, an additional modified copy of *doublesex*, that while absent in the 2001 population (pre-suppressor spread) attained very high frequency (98%) by 2010 (following suppressor spread). This second *doublesex* copy lay adjacent to the ancestral copy and was only present in the genome assembly of the suppressor-containing individual. The data indicate the duplication in this genomic region is found widely across the species range where male-killing is now suppressed but is absent in populations that do not show suppression. Previous work indicated suppression arose in Southeast Asia (28). The observation that the selective sweep of the suppressor in Samoa is associated with broad introgression of genetic material around the *doublesex* region led to the conclusion the suppressor arrived in the Samoan population via migration between 2001 and 2005 (29, 30).

Our data supporting *Hbdsx2*’s role in the process of suppression of male-killing is associative. However, four lines of evidence support it as functioning as the suppressor itself. First, *doublesex* is an *ab initio* candidate gene for male-killer suppression, as it is the key organizer of male/female differentiation whose splicing is known to be altered in the process of male-killing or feminization (20, 27, 37). Indeed, *Ostrinia* cell culture models showed that the *w*Bol1 *Wolbachia* male-killer strain induces modest production of *dsxF* transcripts in male cells, albeit more slowly than was achieved by the non-suppressible *w*Bol1Y *Wolbachia* strain (27). Second, *Hbdsx2* not only lies within the broad region identified previously by recombinational mapping but is also located at the very centre of the selective sweep observed in Samoa. This leads us to infer *Hbdsx2* as either the target of selection itself, or very closely linked to it. Third, the difference between suppressor positive and ancestral forms in this genomic region appears to have a multistage origin, with a duplication event of a colinear region containing *doublesex* and seven other genes followed by one or more rearrangements of the new *doublesex* copy, producing loss of two exons, gain of one exon, alteration of intron length and sequence, and incorporation of upstream intronic material. Contrasting to the modifications observed in *Hbdsx2*, the other genes within the duplicated region are either identical, or near identical, to their orthologous parent in terms of predicted protein sequence and in structure. From this, it is most parsimonious to consider *Hbdsx2* as the direct target of selection as whilst other genes have been duplicated, it alone has been further re-arranged. Finally, as noted above, *Hbdsx2* creates novel *doublesex* transcript isoforms, some of which are male specific and some of which are expressed in both sexes but carry a female-like dimerization domain. These data collectively provide a potential mechanistic path towards suppression, through altering the DSX-*Wolbachia* interaction. Functionally, it is not clear whether a particular novel isoform underpins the suppression phenotype (e.g. the novel male-specific isoform *Hbdsx2*-M2), or suppression depends on a cocktail of novel transcripts. Future research will thus focus on functionally testing the paralogous *doublesex* copy and investigating its interaction with *Wolbachia* proteins or transcripts.

Male-killer driven evolution of *doublesex* represents a novel selective force acting on this key organizer of sexual differentiation, additional to the requirements for sexual dimorphism. Male-killer driven evolution is also consistent with the previously noted pattern of evolution of this gene, where sequences and domains that are expressed only in males evolve rapidly, and female-specific elements slowly (2). We conjecture this new driver may act in opposition to the adaptive state for sexual dimorphism. It is notable that the paralogous copy *Hbdsx2* is predicted to produce DSXF-like proteins in males (defined in terms of a long transcript including a female-like dimerization domain). In this regard, further research should establish whether male functionality is preserved perfectly in individuals carrying the suppressor, or if there is any evidence of feminisation. It is possible that whilst suppression rescues males, it does so to the detriment of male or female function compared to the ancestral state. In this scenario, the evolution of sexually dimorphic and sexually selected traits may be compromised by the ‘greater need’ of rescuing males in the presence of a high prevalence male-killing symbiont (where selection is particularly strong). This scenario would represent an interesting tension between the role of *doublesex* as an organizer of adaptive sexual dimorphism, and the benefit of avoiding sex-specific parasitism.

Our study was motivated by the hypothesis that sex determination diversity may be driven in part by the need to avoid sex specific parasitism, and that suppressors of male-killing are alterations in sex determination (or allied) systems. Male-killing is found across diverse arthropod species, but is a convergent phenotype, reflected in varying interactions with the host sex determination system (19). Suppression of male-killing has been reported or inferred in several cases (24-26, 38), and our case study indicates that the evolution of suppression can be associated with changes in sex determining genes (here a duplication of *doublesex*). Male-killers thus represent a potentially important driver of sex determination system evolution across insects. This thesis can be tested by onward identification of the genetic basis of suppression in other cases, to reveal both the extent to which suppression of male-killing involves changes in sex determining genes, and where it does, whether changes centre on a single component (e.g. *doublesex*) or have multiple target origins (e.g. upstream factors, factors associated with dosage compensation).

## Materials and methods

### Sequencing and assembly of suppressor-positive and suppressor-negative *H. bolina* genomes

To aid fine scale resolution of the region containing the male-killing (MK) suppressor locus, draft genomes of two *H. bolina* individuals were assembled: one from Moorea, French Polynesia that lacks the suppressor, and one originating from Southeast Asia that contains the suppressor.

To this end, High Molecular Weight (HMW) DNA was extracted from one adult female *H. bolina* from Moorea, French Polynesia, which lacks the suppressor locus. Thorax tissue was dissected from the butterfly, ground in liquid nitrogen and HMW DNA extracted following a salt-extraction protocol (https://doi.org/10.1093/nar/25.22.4692). Nanopore libraries were prepared using a SQK-LSK-108 kit following the Nanopore protocol (Oxford Nanopore Technologies, Oxford, UK. Version: GLRE_9052_v108_revD_19Dec2017). The DNA was subsequently sequenced across three Nanopore MinIon FLOMIN106 flow cells. Sequencing adaptors were removed from the Minion reads using porechop (github.com/rrwick/porechop) leaving 2143709 reads, summing 7937446900 bases, with an N50 of 7475 bp. The trimmed dataset was assembled using wtdbg2 (version 2.0) (39), followed by polishing with racon (version 1.5.0) (40) and Pilon (version 1.24) (41) using Illumina reads derived from the same sample.

To produce a genome of a *H. bolina* individual containing the MK suppressor originating from Southeast Asia, abdominal tissue of one male adult butterfly was first snap frozen in liquid nitrogen and then ground immediately using a sterile pestle. HMW DNA was then isolated from this powder using a Qiagen Genomic-tip 20/G and associated buffers following the manufacturers protocol (www.qiagen.com) and subsequently sequenced on a PacBio Revio SMRT Cell (www.pacb.com). Reads were pre-processed using PacBio SMRT Link (version 13.1.0.221970) for adaptor removal and removal of HiFi reads with a quality score (Q) <20. This resulted in a total of 4263428 reads, summing 59952000207 bases, with an N50 of 16307 bp. Trimmed PacBio reads deriving from the Southeast Asian butterfly were assembled into a draft genome using Hifiasm (version 0.19.8-r603) (42), with haplotig duplication purging, followed by three rounds of polishing with Racon (version 1.5.0) (40) using the PacBio reads.

For both of the *H. bolina* genome assemblies, contigs were taxonomically assigned as butterfly, its *Wolbachia* endosymbiont or other taxa using a combination of Blobtools2 (v3.0.0) (43), minimap2 (version 2.24-r1122) (44) and BLAST+ (version 2.12.0 (45). Non-butterfly contigs were removed before further analysis. The final draft *H. bolina* genome assemblies were assessed using QUAST (version 5.0.2) (46) and BUSCO (version 6.0.0) (47) using the Lepidoptera_odb12 database. The Moorea genome had a total length of 420’158’192 bp in 38 contigs, an N50 of 14’525’454 bp and GC content of 32% with BUSCO scores of C:96.4% [S:96.3%, D:0.1%], F:1.1%, M:2.4%, n:5760, E:3.7%. The Southeast Asian genome had a total length of 445’024’243 bp in 74 contigs, an N50 of 14’952’094 bp and GC content of 32%. BUSCO scores were C:99.1% [S:98.9%, D:0.3%], F:0.1%, M:0.8%, n:5760, E:3.4%.

### Selective sweep analysis for fine definition of the genomic region carrying the suppressor

The suppressor of male-killing spread through the Samoa population between 2001 and 2005 in an intense period of selection. Previous work used changes in genetic marker sequences to define the target of selection within the 3cM area delineated by recombination mapping (30). Here, we used whole genome sequencing to define the target of selection with greater precision. DNA was extracted from the abdomen of wild *H. bolina* females collected in Samoa in 2001 and 2010 using phenol:chloroform followed by ethanol precipitation and purification with AMPure XP beads. Samples were sequenced using the Illumina NovaSeq platform using S4 chemistry (2×150bp reads). The raw fastq files were trimmed for the presence of Illumina adapter sequences with Cutadapt (version 1.2.1) using the option -O 3, so that the 3’ end of any reads which match the adapter sequence for 3 bp or more are trimmed. The reads were further trimmed using Sickle (github.com/najoshi/sickle; version 1.200) with a minimum window quality score of 20. Reads shorter than 15 bp after trimming were then removed.

Genome-wide changes in genetic variation across the time period – from before the suppressor of male-killing was present on the islands (2001) to after the suppressor locus has spread (2010) were identified and analysed. To this end, the Illumina reads sequenced from each butterfly were mapped to the Moorea draft genome (lacking the suppressor) using BWA-MEME (version 1.0.5) (48). The resultant SAM file was processed using SAMtools (version 1.18) (49) – removing unmapped reads and sorting then indexing the mapped reads. Genome-wide genetic variants were called for each sample using BCFtools mpileup (version 1.18) (49), restricting the analysis to biallelic single nucleotide polymorphisms (SNPs), which were then filtered using vcftools (version 0.1.17) (50), setting the minimum depth at 5, and removing low quality samples (missing >50% of the data).

Genetic differentiation (F_ST_) between the 2001 and 2010 Samoa populations was calculated for each contig in the Moorea genome using the SNP data using VCFtools (version 0.1.17) (50), with weighted F_ST_ being calculated across windows of 10000bp. Read depth was also calculated using the mapped Illumina sequencing data for each sample using SAMtools mpileup (version1.18) (49).

### Ascertaining the genetic architecture of suppression through comparisons of suppressor-bearing and suppressor-deficient genomes

In order to identify differences between the suppressor-bearing and suppressor-deficient genomes within the region demonstrating high genetic differentiation (F_ST_), the contigs from each genome containing the highly differentiated region (and encoding *doublesex*) were aligned in Geneious (www.geneious.com). The two *doublesex* regions within the duplicated locus to which the suppressor mapped were then annotated using previously identified *doublesex* isoforms and exon sequences (27). Briefly, the sequences of the eight previously identified exons were mapped to both *doublesex* regions to determine exon–intron boundaries and exon orientations, allowing the genomic structure and rearrangements between the two copies to be characterised. The two *doublesex* regions were then aligned using Mauve (version 20150226, build 10) (51) to compare sequence similarity across the duplicated regions, including both exonic and intronic sequences.

### Association of suppression and changes in *doublesex* over space

To further investigate the genetic structure of the suppressor locus (i.e., the duplication of *doublesex* regions), Nanopore sequencing data previously obtained from *H. bolina* females collected in Ishigaki (Japan) and Yogyakarta (Indonesia) (27) were re-analyzed. Contigs containing the *doublesex* gene were identified through a series of Blast searches and extracted from the assembly. These contigs were then polished 3–5 times using Illumina short-read data from the corresponding lines, applying Pilon (v1.24) (41) and minimap2 (v2.28-r1209)(44). Sequence homology between the assembled contigs and the *doublesex* regions of the Southeast Asia genome was assessed using Blastn and Mauve (version 20150226, build 10) (51), and to confirm the presence of duplicated *doublesex* copies, Nanopore reads were mapped to Southeast Asia genome using minimap2. Reads specifically aligned to the original and duplicated *doublesex* regions (referred to as copy 1 and copy 2) were extracted using SAMtools, then re-mapped and visualized with IGV (v2.17.4)(52).

Suppressor-specific markers were designed to target an intronic region of *doublesex* shared by the second-copy *doublesex* (*Hbdsx2*) in Southeast Asia, Yogyakarta, and Ishigaki samples but absent from the first-copy *doublesex* (*Hbdsx1*) in Southeast Asia, Yogyakarta, Ishigaki, and Moorea populations. Candidate regions were identified by manual sequence alignment in MEGA (v7)(53), and primers amplifying 100–200 bp fragments were designed using Primer-BLAST (www.ncbi.nlm.nih.gov/tools/primer-blast/). The primers were validated using suppressor-bearing and suppressor-deficient Ishigaki matrilines with EmeraldAmp Max Master Mix (TaKaRa) under the following PCR conditions: 94°C for 3 min; 35 cycles of 94°C for 30 s, 58°C for 30 s, and 72°C for 30 s; followed by a final extension at 72°C for 7 min. The validated marker (dsx.reg2.cand12.401-421F2 and dsx.reg2.cand12.549-569R2; Table S2) was then used to genotype previously collected DNA samples to determine suppressor prevalence worldwide.

For the individuals from Samoa 2001 and Samoa 2010, the *Hbdsx2* genotype was estimated directly through the presence of reads at the *Hbdsx2* specific region, and where present their read depth compared to the *doublesex* specific region (0.5 = heterozygote, 1.0 = homozygote). F_ST_ between samples before and after suppression at the locus were calculated using the method of Weir and Cockerham (32).

### RNA and DNA extraction from *H. bolina* for *Hbdsx* Isoform analyses

RNA and DNA was individually extracted from embryos of the suppressor-free and suppressor-bearing lines collected from Ishigaki, Japan by Arai et al (27). Late-stage embryos (four days post oviposition, forming black head capsule) were homogenized in ISOGEN II to extract RNA as described in Arai et al (27). In brief, 0.4 times the volume of UltraPure distilled water (Invitrogen) was added to the ISOGEN II homogenates, which were centrifuged at 12000 × *g* for 15 min at 4°C to pellet proteins and DNAs. The resulting supernatant was mixed with the same volume of isopropanol to precipitate RNAs; then, the resulting solutions were centrifuged at 20,400 × *g* and 4°C for 120 min. The RNA pellets were washed with 80% ethanol and were centrifuged at 20,400 × *g* and 4°C for 30 min. After removing all supernatant, the pellets were dried for 5 min at room temperature, eluted in 10 µL of UltraPure distilled water (Invitrogen), and stored at −80°C until subsequent experiments. DNA was also extracted from the pellets of the ISOGEN II homogenates using DNeasy Blood & Tissue Kits (Qiagen, Hyden, Germany) following the manufacture’s protocol. Total DNA from each individual was eluted in 10 µL of UltraPure distilled water (Invitrogen).

### Molecular sexing and detection of *Wolbachia* genes

The extracted DNA was used to detect the *Wolbachia* genes (universal *wsp* and the unsuppressed *w*Bol1Y-specific *Hb-oscar* gene) and female-specific W chromosome to confirm the karyotype-based sex. *Wolbachia* genes *wsp* and *Hb-oscar* were amplified using Emerald Amp Max Master Mix (TaKaRa) at 94°C for 3 min; 35 cycles of 94°C for 30 s, 58°C for 30 s, and 72°C for 30 sec; and a final extension at 72°C for 7 min. *H. bolina* W chromosome marker was amplified using KOD FX Neo (Toyobo Co., Ltd.) at 94°C for 2 min, followed by 45 cycles of 98°C for 10 s, 58°C for 30 s, and 68°C for 30 s. All primer information is available at Table S2.

### RT treatment, *Hbdsx* detection and classification of isoforms

Total RNA (100–300 ng) was reverse-transcribed using PrimeScript™ II Reverse Transcriptase (TaKaRa, Shiga, Japan) at 30°C for 10 min, 45°C for 60 min, and 70°C for 15 min. Then, cDNA was amplified using KOD FX Neo (Toyobo Co., Ltd.) with the primers HbExon3.123F and HbExon7.51-70R (Table S2). The PCR conditions used were as follows: 94°C for 2 min, followed by 40 cycles of 98°C for 10 s, 62°C for 30 s, and 68°C for 30 s. PCR was performed at the same condition as mentioned above, and amplicons were subjected to electrophoresis on 1.5% agarose Tris-borate-EDTA buffer (89 mM Tris-borate, 2 mM EDTA) gels.

We performed both TA cloning and NGS-based sequencing targeting the amplicons amplified using the primers HbExon3.123F and HbExon7.51-70R with KOD FX Neo (Toyobo Co., Ltd.). For TA cloning, 20 μL of the PCR amplicons were incubated with 1 μL of A-attachment Mix (Toyobo Co., Ltd.) at 60 °C for 30 minutes. The resulting products were purified using the QIAquick PCR Purification Kit (Qiagen) and ligated into the pCR™2.1 vector using the TA Cloning™ Kit with pCR™2.1 vector (Invitrogen). The ligation products were transformed into NEB 5-alpha competent cells (New England Biolabs) following the manufacturer’s protocol. Colony PCR was performed using T7 and HbExon7.51-70R primers with GoTaq® G2 Master Mix (Promega), targeting at least 48 white colonies. The PCR conditions used were as follows: 94°C for 2 min, followed by 35 cycles of 98°C for 10 s, 55°C for 30 s, and 68°C for 30 s. Plasmids were extracted from single-colony *E. coli* cultures using the PureYield™ Plasmid Miniprep System (Promega), also following the manufacturer’s instructions. The plasmids were sequenced using the T7 primer at Eurofins Genomics.

For amplicon sequencing, the same PCR amplicons used for TA cloning—derived from four *w*Bol1J-infected samples (suppressor-positive and suppressor-negative males and females)—were sequenced at Azenta (Genewiz). Briefly, the purified amplicons were subjected to library preparation for paired-end 250 bp (PE250) sequencing. Adapter sequences and low-quality reads (Q score < 20) were removed using Trimmomatic (v0.39) Trimmomatic (v0.39)(54), and paired-end reads were merged for downstream analysis. Sequence homology between the TA-cloned isoforms and the merged read pairs was assessed using blastn, and the best-hit isoform for each read pair was annotated. Isoform counts were then calculated to assess the relative abundance of each *doublesex* isoform across the suppressor-bearing and suppressor-deficient *wBol1J*-infected male and female samples.

## Data Availability

Sequencing data and draft genome assemblies from Southeast Asia, Moorea and Samoa were deposited to NCBI Genbank under BioProject PRJNA1544910. This includes the *Hypolimnas bolina* long read sequencing data and draft genome assemblies originating from Southeast Asia (BioSample SAMN64243106, SRA accession SRR41962745), and French Polynesia: Moorea (BioSample SAMN6424349, SRA accession SRR41962746). The Illumina reads from 94 samples collected in Samoa are under SRA accessions: SRR41540625 - SRR41540718. Amplicon sequencing data of *Hbdsx* transcripts have been deposited in the DDBJ Sequence Read Archive (DRA) under BioProject accession number PRJDB45922 (Run accession numbers DRR1214078–DRR1214081). The *Hbdsx* transcript sequences have been deposited in the DDBJ/ENA/GenBank databases under accession numbers LC853266–LC853272 and LC956233–LC956234.

## Acknowledgements and funding sources

We would like to acknowledge the contribution of Dr. Emily Dyson to the early collection and breeding work conducted in Samoa, and Dr Olga Paulouskaya for technical assistance in DNA preparation and QC. We’d also like to thank the Government of Independent Samoa for granting us permission to work on the islands, and to Luana von Riche for her invaluable assistance while conducting the fieldwork.

E. Hornett and G. Hurst acknowledge support from the BBSRC (Grant BB/Y513209/1). G. Hurst I Saccheri, N Wedell and C Jiggins acknowledge support from the NERC (Grants NE/N010434/1 and NE/E003095/1). The laboratory work was supported by the UK Natural Environment Research Council (NERC) Environmental Omics Facility.

H. Arai acknowledges support from the Japan Society for the Promotion of Science (JSPS) Research Fellowships for Young Scientists [Grant Number 19J13123 and 21J00895], JSPS Overseas Research Fellowship [202460011], JSPS Grant-in-Aid for Scientific Research [Grant Number 22K14902], JSPS Overseas Challenge Program for Young Researchers (2019) with RISTEK Foreign Research Permit [1539057329]. H. Arai and G. Hurst also acknowledge support from the UKRI Postdoc Guarantee TFS for Marie Skłodowska-Curie Fellowship (EP/Z53383X/1).

