## Supplementary Information for "Male-killing *Wolbachia* drive evolution of the core sex determination gene *doublesex*"

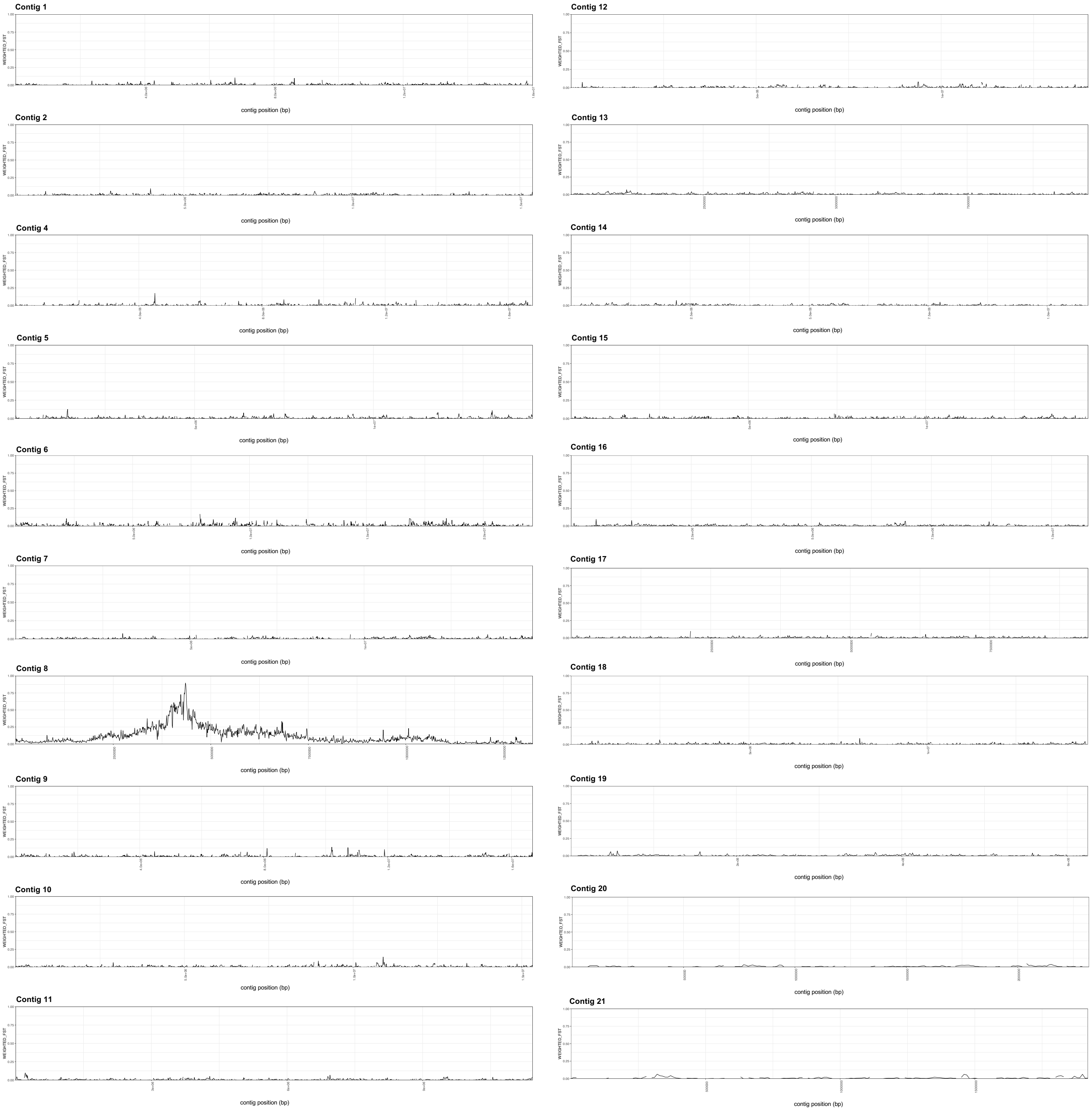


**Figure S1.** $F_{ST}$ between Samoa 2001 and Samoa 2010 populations for each contig in the reference genome lacking the suppressor of male-killing

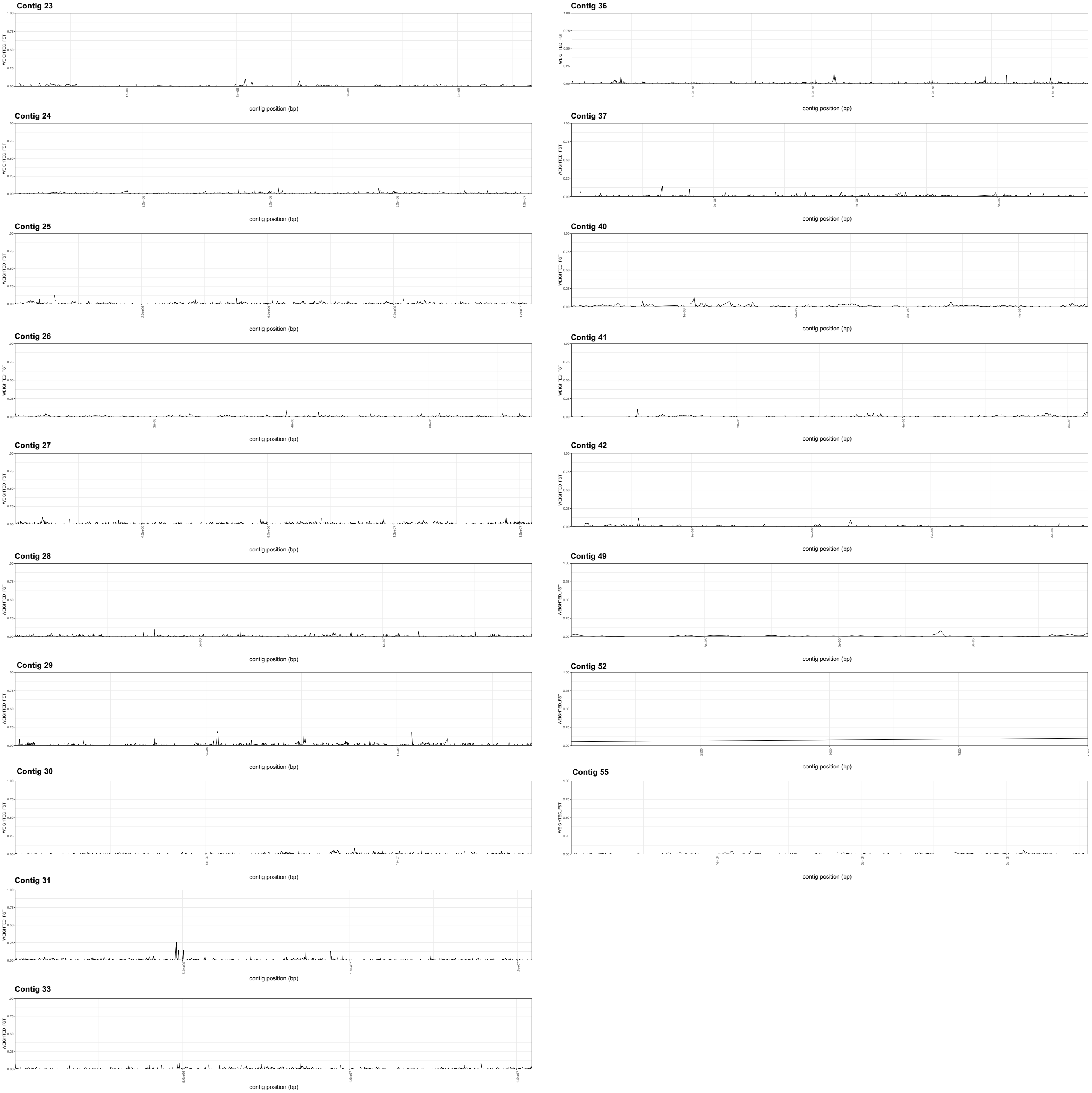


**Figure S1. continued.** $F_{ST}$ between Samoa 2001 and Samoa 2010 populations for each contig in the reference genome lacking the suppressor of male-killing

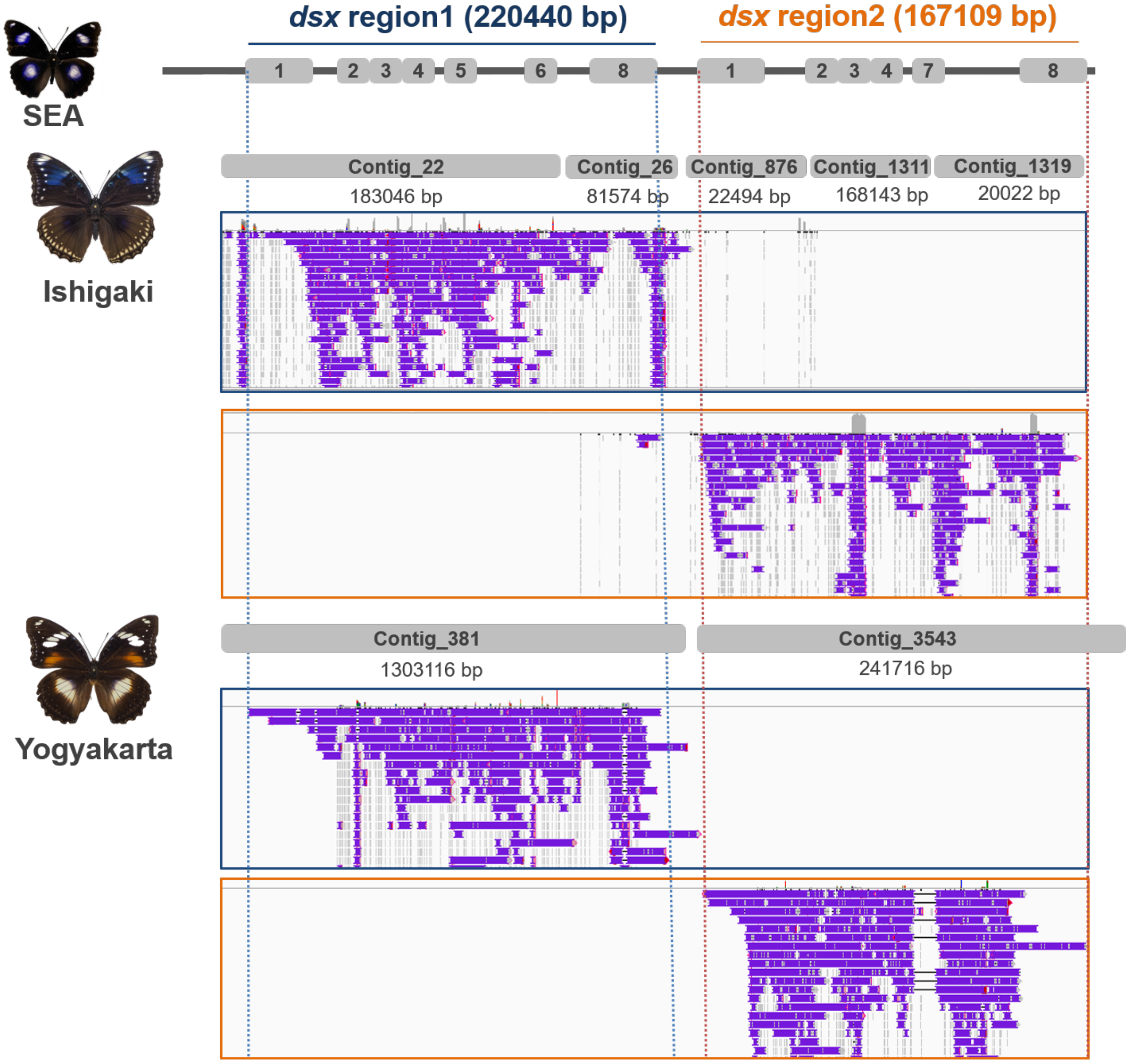


**Figure S2. *Hbdsx* duplication in *H. bolina* from Ishigaki and Yogyakarta.** The genomic organization of the two *Hbdsx* regions identified in the newly sequenced Southeast Asian (SEA) population is shown at the top, with exons represented by grey numbered boxes. The presence and genomic structure of the two *Hbdsx* regions were examined in previously published Nanopore sequencing data from the Ishigaki and Yogyakarta populations (Arai et al., 2025). Assembled contigs spanning the corresponding regions are shown above the read alignments. Nanopore long reads were mapped to the SEA reference sequence, with reads specifically mapping to doublesex (*dsx)* region 1 and *dsx* region 2 shown separately in the blue- and magenta-bordered panels, respectively. The correspondence of the two regions between the SEA reference and the Ishigaki and Yogyakarta assemblies supports the presence of the *Hbdsx* duplication in both populations.

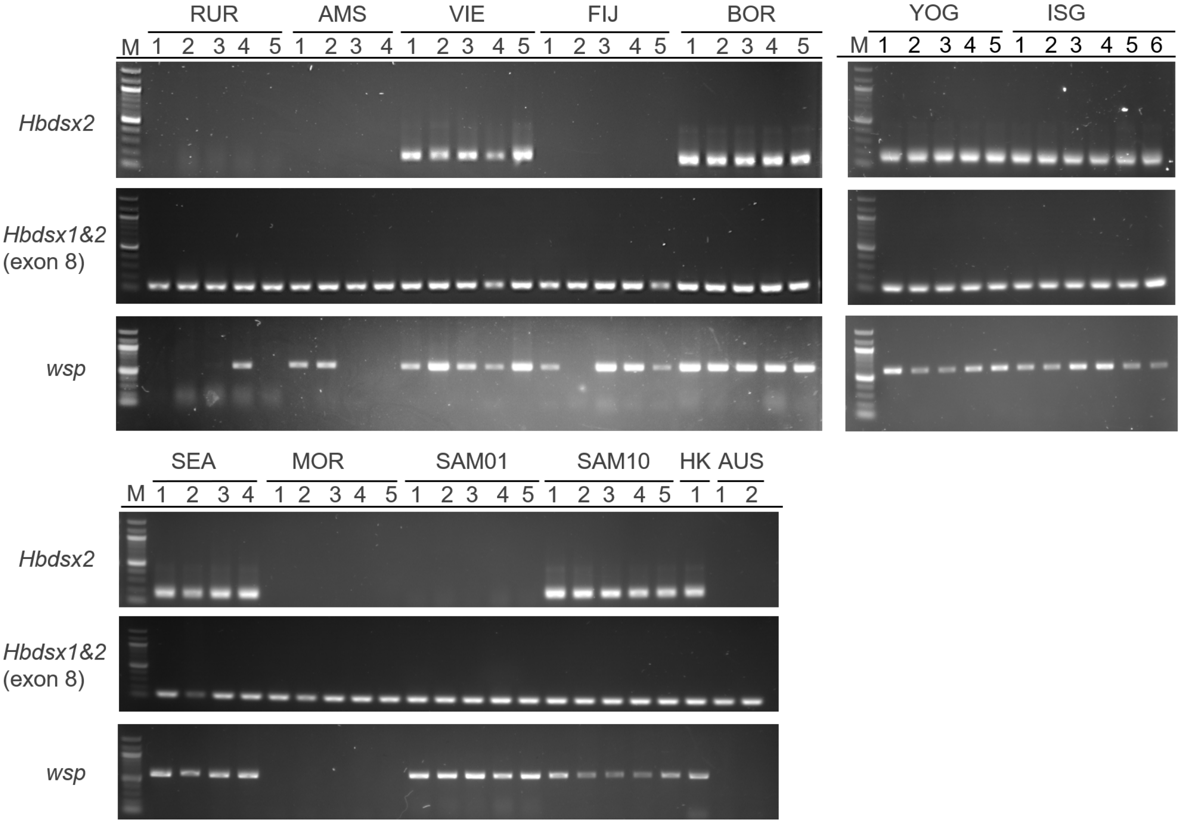



**Figure S3. Individual results of *Wolbachia* and *dsx* suppressor PCRs.** PCR screening of individual *H. bolina* from different geographic populations. The upper panels show amplification using *Hbdsx2*-specific primers to detect the suppressor-associated duplicated *dsx* copy. The middle panels show amplification of exon 8, which is shared between *Hbdsx1* and *Hbdsx2*, as a control for genomic DNA amplification. The lower panels show amplification of the *Wolbachia* surface protein gene (*wsp*) to determine *Wolbachia* infection status. Numbers above the lanes indicate individual samples, and M indicates the DNA size marker. Population abbreviations: RUR, Rurutu; AMS, American Samoa; VIE, Vietnam; FIJ, Fiji; BOR, Borneo; YOG, Yogyakarta; ISH, Ishigaki; SEA, Southeast Asia; MOR, Moorea; SAM01, Samoa 2001; SAM10, Samoa 2010; HK, Hong Kong; AUS, Australia.

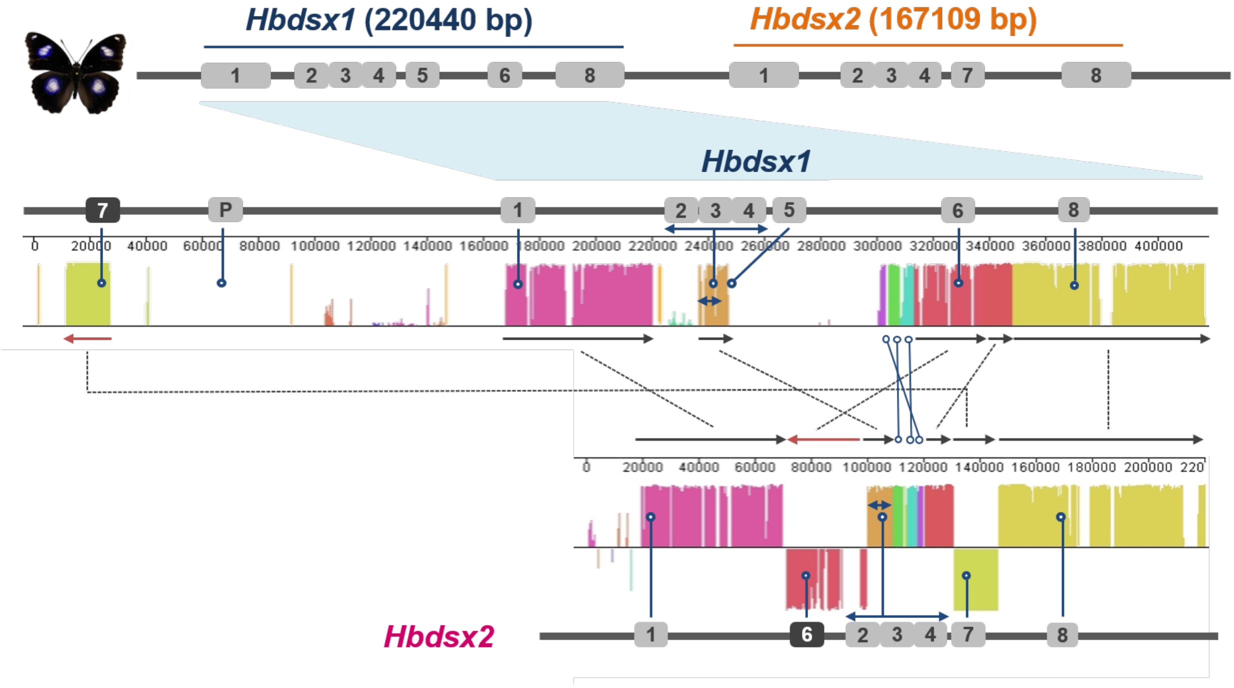


**Figure S4. Genomic organization and exon structures of *Hbdsx1* and *Hbdsx2*.** Exons are shown as grey boxes and numbered according to their correspondence between the two copies. Black boxes indicate exons located in the reverse orientation as a result of genomic rearrangements; these inverted exons were not detected in any expressed *Hbdsx* isoforms. Arrows indicate the orientation of genomic regions, and blue lines indicate the positions of corresponding exons.

**Table S1.** Distribution of amplicon sequencing reads assigned to *Hbdsx* isoforms in suppressor-negative (Sup−) and suppressor-positive (Sup+) males and females. The number of reads assigned to each *Hbdsx* isoform is shown for each sample. Total reads represent the total number of sequencing reads analyzed, while unassigned reads represent those that could not be assigned to any *Hbdsx* isoform.

| Reads | Sup- male | Sup- female | Sup+ male | Sup+ female |
| --- | ---: | ---: | ---: | ---: |
| Total reads | 45049 | 26291 | 50778 | 32908 |
| Hbdsx-M1 | 38496 | 0 | 16189 | 0 |
| Hbdsx-M2 | 0 | 0 | 14201 | 0 |
| Hbdsx-M3 | 0 | 0 | 9 | 0 |
| Hbdsx-F1 | 0 | 14468 | 0 | 3057 |
| Hbdsx-F2 | 0 | 7441 | 0 | 1894 |
| Hbdsx-F3 | 0 | 0 | 7738 | 13621 |
| Hbdsx-F4 | 0 | 0 | 8147 | 9547 |
| Hbdsx-F5 | 0 | 0 | 1140 | 1370 |
| Hbdsx-F6 | 0 | 0 | 738 | 1163 |
| Unassigned | 6553 | 4382 | 2616 | 2256 |

**Table S2. Primers used in this study**

| Target | Primers | Primer sequences (5'-3') |
| --- | --- | --- |
| *Hb-oscar* | Hm/Hb/Eh-Oscar.qF | GGACCAGTAGAAGCACCTATA |
| | Hm/Hb/Eh-Oscar.qR | AACACGACTAGCTTCAGGAC |
| *wsp* | wspF81 | TGGTCCAATAAGTGATGAAGAAAC |
| | wspR691 | TGGAGTAGCGTTTAATTTTT |
| *COI* | LepF: | ATTCAACCAATCATAAAGATATTGG |
| | LepR: | TAAACTTCTGGATGTCCAAAAAATCA |
| *Hbdsx1 and 2* | HbExon3.123F | GCGTCGCGGAAGATAGATGA |
| | HbExon7.51-70R | TGCCACTCCTTGATGTCGTC |
| | Hbdsx.exon8F.66 | GGCATCGAATAAGTGCGGGA |
| | Hbdsx.exon8.168-188R2 | GGTACTCTCTTCGGTGTCGC |
| *Hbdsx2* | dsx.reg2.cand12.401-421F2 | AATCGTTGACTTTCGGGACAC |
| | dsx.reg2.cand12.549-569R2 | CACCCAGGGGGAACTGTAAAA |
| W chr | HbW-3141-362F1qRT/G | AAAAACTGCGATGGGCGAGA |
| | HbW-3141-480R1qRT/G | CGCGGAATACCGGAAACTGC |
